# Dominant resistance to watermelon chlorotic stunt virus from egusi watermelon (*Citrullus mucosospermus)* is polygenic and controlled by a major QTL on chromosome 1

**DOI:** 10.64898/2026.12.21.775756

**Authors:** Tal Isaacson, Tali Sufrin Ringwald, Dana Gelbart, Moshe Lapidot, Amit Gur

**Author notes:** These authors contributed equally to this work (Tal Isaacson, Tali Sufrin Ringwald).

## Abstract

Watermelon chlorotic stunt virus (WmCSV) is an economically important whitefly-transmitted begomovirus that causes severe disease and substantial yield losses in watermelon (*Citrullus lanatus*). Genetic resistance offers a promising strategy for sustainable disease management, but resistance sources and their genetic basis remain insufficiently characterized. Here, we characterized a resistance source in *egusi* watermelon *(Citrullus mucosospermus)* accession DW, dissected its genetic architecture in two segregating populations, and validated a major resistance-associated quantitative trait locus (QTL) in an advanced backcross population.

Following whitefly-mediated inoculation with WmCSV, DW plants remained symptomless and accumulated very low levels of viral DNA, whereas the cultivated varieties Crimson Sweet (CS) and Charleston Gray (CG) developed severe symptoms. All F₁ progeny from crosses between DW and either susceptible cultivar remained resistant, supporting dominant inheritance. Two F₂ populations derived from DW × CS and DW × CG, each comprising approximately 120 individuals, were evaluated to investigate the genetic architecture of resistance. Bulked-segregant analysis coupled with sequencing (BSA-Seq) identified a major QTL on chromosome 1 common to both populations, alongside additional minor QTLs on chromosomes 2, 4, 7, and 11. These findings suggest that resistance is associated with a major locus and additional genetic factors.

To validate the chromosome 1 QTL in a cultivated genetic background, a marker-assisted advanced backcross population (BC₄F₂) was developed using CS as the recurrent parent. Plants homozygous for the DW allele at the target region exhibited significantly higher resistance levels compared to plants homozygous for the CS allele, providing independent evidence that the chromosome 1 region contributes to WmCSV resistance.

This study establishes DW as a promising source of dominant WmCSV resistance and identifies a major resistance-associated QTL supported by two segregating populations and validated in an advanced backcross population. These findings provide a foundation for fine-mapping, candidate-gene identification, and development of molecular markers for resistance breeding. Ultimately, the incorporation of DW-derived resistance into cultivated watermelon could help reduce disease-associated yield losses and reliance on insecticide-based whitefly management.

**Key message:** The egusi watermelon accession DW provides a promising source of dominant WmCSV resistance, with a major chromosome 1 QTL validated in an advanced backcross population, supporting its use in resistance breeding.

## Introduction

Watermelon chlorotic stunt virus (*WmCSV*) is one of the most economically important viral pathogens affecting cucurbit production in arid and semi-arid regions of the world (Antignus et al. 2003; Abudy et al. 2010; Domínguez-Durán et al. 2018; Iqbal 2025). Belonging to the genus *Begomovirus* within the family *Geminiviridae*, WmCSV is a bipartite, whitefly-transmitted virus that causes severe disease in cultivated watermelon (*Citrullus lanatus*), but also infects several other cucurbit crops, including melon (*Cucumis melo*), squash and pumpkin (Bananej et al. 2002; Abudy et al. 2010). WmCSV probably originated from Sudan and Yemen, and symptomatic watermelons were described in the late 1980’s (Bedford et al. 1994). However, the first two isolates of the virus that were cloned and sequenced were from Sudan and Iran (Kheyr-Pour et al. 2000). Since its first identification in Israel during late 2002 (Abudy et al. 2010), the virus has spread throughout the Middle East, North Africa, the Mediterranean Basin, and parts of Asia and Mexico, where it has become a major constraint to cucurbit production (Kheyer-Pour et al. 2000; Bananej et al. 2002; Lapidot et al. 2014a; Domínguez-Durán et al. 2018). Recently, WmCSV emerged in the southwestern USA, highlighting its continuing global emergence (Fontenele et al. 2021; Wintermantel et al. 2024).

WmCSV has a circular single-stranded DNA genome divided into two genomic components, DNA-A and DNA-B, each encapsulated within characteristic twinned (geminate) particles (Domínguez-Durán et al. 2018). Like all begomoviruses, WmCSV is transmitted exclusively by the whitefly (*Bemisia tabaci*) in a persistent and circulative manner, i.e., the insect is able to retain and transmit the virus for prolonged periods following acquisition (Domínguez-Durán et al. 2018; Devendran et al. 2023). Consequently, disease epidemiology is closely linked to vector abundance and spread.

Symptoms of WmCSV vary depending on host species, and environmental conditions. In watermelon, infected plants typically develop severe chlorosis, interveinal yellowing, leaf curling, reduced leaf size, shortened internodes, and stunting (Kheyr-Pour et al. 2000; Bananej et al. 2002). Early infection frequently results in severe yield losses or complete crop failure. Melon generally exhibits mosaic, chlorotic mottling, and reduced vegetative growth, with significant reductions in fruit yield and market quality (Sufrin-Ringwald et al. 2011).

The epidemiology of WmCSV is mainly influenced by whitefly pressure, susceptible hosts availability, weed reservoirs, cropping practices, and environmental conditions (Navas-Castillo et al. 2011). Numerous cultivated and wild cucurbit species support virus replication and contribute to virus survival between growing seasons (Abudy et al. 2010). Under conditions of high whitefly pressure, disease incidence can rapidly approach 100%, resulting in devastating economic losses throughout affected production regions (Navas-Castillo et al. 2011; Devendran et al. 2023).

Current management strategies rely on integrated disease management, combining vector suppression by insecticides spray, reflective mulches, insect-proof netting, removal of infected plants, weed control, optimized planting dates, and the use of healthy transplants (Lapidot 2014b et al.; Rojas et al. 2018). As watermelon is grown mainly in open fields, chemical control is the most efficient way to reduce whitefly populations, but also can negatively affect the environment, as well as beneficial insects. Moreover, chemical control has become increasingly ineffective due to the ability of whiteflies to develop resistance to insecticides and the efficiency of virus transmission before insect mortality (Lapidot et al. 2014b; Rojas et al. 2018). Consequently, host genetic resistance is widely regarded as the most sustainable and environmentally sound strategy for long-term management of whitefly-transmitted viruses in general, and particularly for WmCSV (Lapidot et al. 2002).

Despite its agricultural importance, naturally occurring resistance to WmCSV remains limited in cultivated cucurbits. Most commercial watermelon cultivars are highly susceptible and develop severe disease following infection. Nevertheless, screening studies have identified variation in disease severity among cultivated accessions and wild relatives, suggesting that partial resistance or tolerance exists within available germplasm (Abudy et al. 2010). Such resistance is generally characterized by delayed and/or reduced severity of symptom development, reduced virus accumulation, or maintenance of plant productivity despite infection. However, immunity has not been identified, and the underlying genetic mechanisms of resistance remain largely unknown. Given the continuing geographic expansion of WmCSV, increasing whitefly populations, in cucurbit producing regions, and growing demand for sustainable crop protection, identification of novel WmCSV resistance sources remains a high priority for cucurbit improvement.

The rapid development of genomic resources over the past two decades has transformed genetic research and crop improvement in cucurbits. High-quality reference genomes, dense genetic maps, large germplasm collections, and high-throughput sequencing technologies now provide powerful tools for dissecting complex traits, including disease resistance, fruit quality, abiotic stress tolerance, and yield components. In watermelon, these resources have accelerated quantitative trait locus (QTL) mapping, genome-wide association studies (GWAS), and marker-assisted selection (MAS). The first reference genome of cultivated watermelon (Guo et al. 2013) and subsequent chromosome-scale assemblies have enabled detailed investigations of genome evolution, domestication, and trait inheritance (Guo et al. 2019). Large-scale resequencing projects involving diverse *Citrullus* germplasm have identified millions of single nucleotide polymorphisms (SNPs) and generated dense marker datasets suitable for high-resolution genetic mapping (Sun et al. 2026).

Disease resistance has become a major focus of cucurbit genetic and genomic research. Genetic mapping studies have identified resistance genes and quantitative trait loci (QTL) controlling resistance to several economically important pathogens in watermelon, including Fusarium wilt (Ganaparthi et al. 2024), bacterial fruit blotch (Yeo et al. 2022) and multiple viral diseases such as Papaya ringspot virus (Branham et al. 2020). These studies have enabled the development of molecular markers for marker-assisted breeding and illustrate the power of modern genomic approaches for disease resistance improvement. In contrast, the genetic architecture of resistance to WmCSV remains largely unexplored in watermelon. Despite the availability of genetically diverse *Citrullus* germplasm, genomic analyses of WmCSV resistance in watermelon remains extremely limited.

In the current study, we report on the discovery and genetic characterization of a dominant WmCSV resistance source from the *egusi watermelon (Citrullus mucosospermus)* accession, DW. The resistance is shown to be polygenic with a major QTL (qWmCSV1.1) mapped to chromosome 1. We validated the independent effect of qWmCSV1.1 in multiple segregating populations, including in advanced backcross lines, and we demonstrate the potential of this resistance source and genetic locus for watermelon breeding.

## Materials and Methods

### Plant materials

The resistant parent in this project is the *egusi watermelon (Citrullus mucosospermus)* accession DW, a publicly available landrace from Sudan reported to be used locally for edible seeds (**Fig. 4F**). Four cultivated watermelon (*Citrullus lanatus*) inbred varieties were used as susceptible parents: Crimson Sweet (CS), Charleston Gray (CG), Red & Sweet (R&S), and Dixilee (DL). F_1_, F_2_ and backcross (BC) seeds were generated at the open-field and green-house at the Newe Yaar research center. Advanced backcross populations carrying the qWmCSV1.1 introgression from DW were generated according to the scheme described in **Fig. 4A**. From BC_1_ onwards, seeds were genotyped before sowing with markers flanking the qWmCSV1.1 confidence interval. Only seeds that were heterozygotes at both flanking markers (**Table S1**) were selected and sown for another backcross cycle towards the respective recurrent parent, and for self-pollinations.

### Field experiment on advanced BC lines

Advanced BC lines alongside their respective recurrent elite watermelon parents (CS, CG, R&S, DL) were directly sown at an open field experiment at the Newe Ya’ar Research Center, northern Israel (32° 43′ 05.4″ N 35° 10′ 47.7″ E) in the spring of 2025. Two BC lines from each background were sown with 5-12 plants per plot. At maturity, 5-10 fruits were harvested from each line and used for phenotypic evaluation and imaging. Concentrations of total soluble solids (TSS, expressed in °Brix) were measured from fruit flesh samples using a hand-held refractometer (Atago, Tokyo, Japan). These appearance and fruit quality properties were compared between the BC lines and respective recurrent parent (**Fig. 4**).

### Controlled inoculation with WmCSV and whitefly maintenance

Whitefly (Bemisia tabaci MEAM1/biotype B) colonies reared on cotton (Gossypium hirsutum L.) were used for WmCSV (GeneBank Acc. No EF201809 and EF201810) inoculation as described (Abudy et al. 2010). Whiteflies were provided a 48-h acquisition access period (AAP) on WmCSV-infected watermelon plants (cv. Malali), followed by a 48-h inoculation access period (IAP) on test plants. Following the IAP, the test plants were treated with imidacloprid (Bayer, Leverkusen, Germany). The plants were maintained in an insect-proof greenhouse at 26-32°^C^ and monitored for appearance of symptoms.

### Disease severity rating

Disease Severity Index (DSI) was evaluated according to a 0-to-3 scale (**Fig. 1B**) as follows: (0) no visible symptoms, inoculated plants showing the same growth and development as non-inoculated plants; (1) mild chlorosis of the plant apex, no leaf curling; (2) some yellowing and minor curling of the plant apex; (3) severe apical leaf curling, plant stunting, pronounced chlorosis. Disease severity was evaluated 3-4 weeks after inoculation.

**Figure 1:**
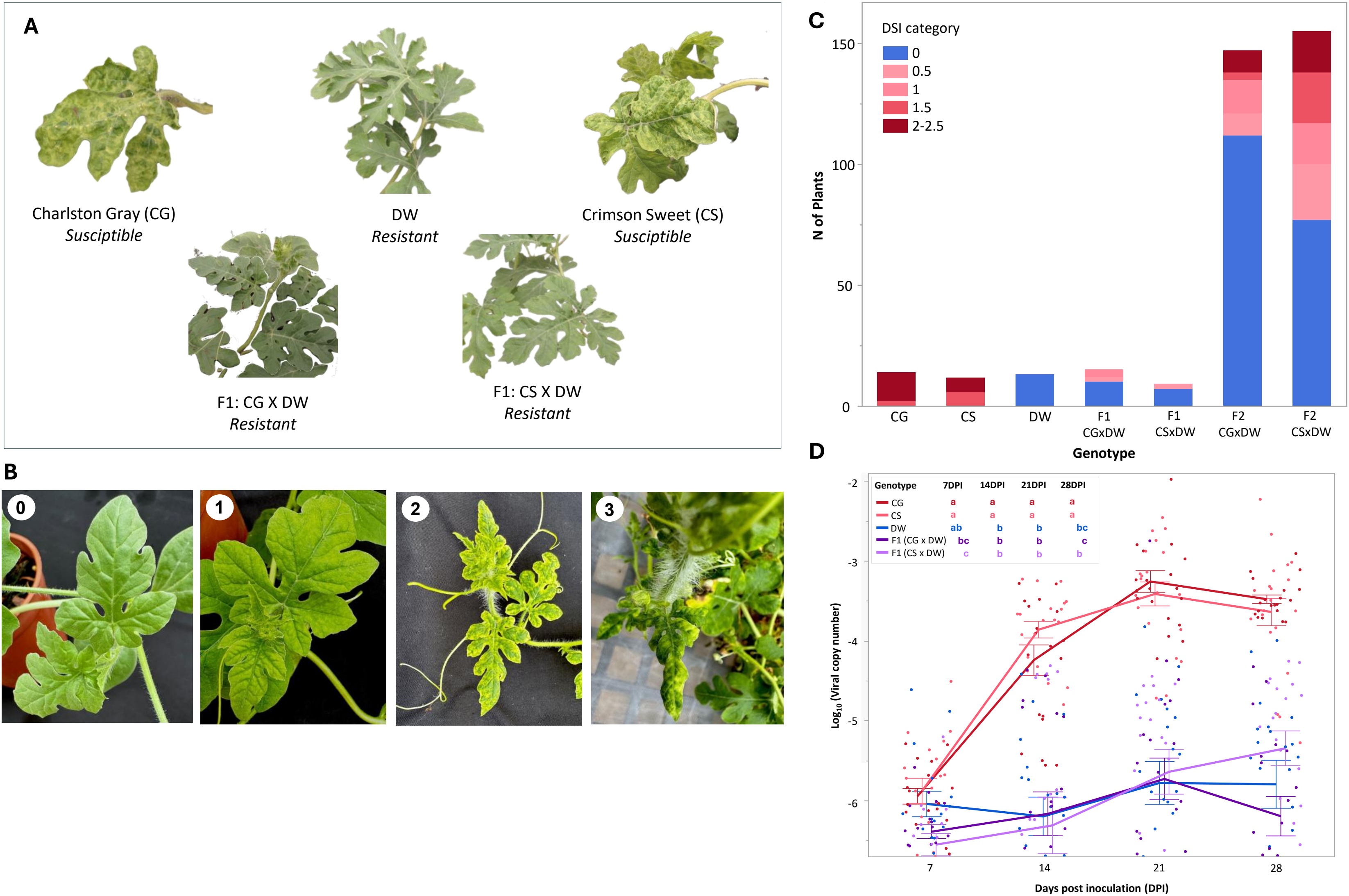
Response of DW, CS, CG and the F1 hybrids to WmCSV inoculation and segregation in F2s. A) Leaf images of inoculated plants, showing the susceptible lines CG and CS and the resistant line DW and the two F_1_ hybrids (CG x DW and CS x DW). B) Leaf images of the Disease Symptoms Index (DSI) scale used for scoring inoculated plants in this study. C) Distribution of DSI values following WmCSV inoculation of CG, CS, DW, and their derived F_1_s and F_2_s. D) Viral DNA titer following WmCSV inoculation in CG, CS, DW, and their derived reciprocal F_1_s. Pictures in A and B were taken 28 days after inoculation.

### Quantification of WmCSV DNA in the Infected Plants

WmCSV DNA copy number in infected plants was determined using quantitative real-time PCR (qPCR). Total DNA was extracted from plant apices using CTAB (Fulton et al. 1995) and diluted to 0.1 ng/µl before use. Individual plants, each analyzed with two technical replicates, were used for analysis, and 18S ribosomal DNA was used as a reference. The primers were: WmCSVPL (5’-TTTCGATACATGGGCCTGTT-3’, nucleotides 49 to 69) and WmCSVPR (5’-TAGCTGGAAATGGGGTTTTG-3’, nucleotides 399 to 379) for WmCSV amplification, and 18S_RT_F (5’-GCGACGCATCATTCAAATTTC-3’) and 18S_RT_R (5’-TCCGGAATCGAACCCTAATTC-3’) for 18S amplification.

Cycle threshold (Ct) values were determined using a StepOnePlus real-time PCR system (Thermo Fisher Scientific) with qPCRBIO SyGreen Blue Mix Hi-ROX (PCR Biosystems). ΔCt was calculated by subtracting the Ct of the reference gene (18S) from the Ct of the virus. WmCSV DNA accumulation was plotted as 2-ΔCT.

### DNA preparation, SNP genotyping and whole-genome sequencing

DNA isolations were performed using the GenElute™ Plant Genomic Miniprep Kit (Sigma-Aldrich, St. Louis, MO, USA). DNA quality and quantification were determined using a Nanodrop ND-1000 (Nanodrop Technologies, Wilmington, DE, USA) spectrophotometer, electrophoresis on an agarose gel (1.0%), and Qubit® dsDNA BR Assay Kit (Life Technologies, Eugene, OR, USA).

Whole-genome sequencing of gDNA of WmCSV resistant and susceptible bulks was performed by Syntezza Bioscience (Jerusalem, Israel). For each sample, 200 ng of total genomic DNA were fragmented with Covaris-S220 for an average fragment size of 300 bp. For library preparation, the xGen Prism DNA Library Prep Kit (IDT) was used, and 250 ng of each library were sequenced by Novaseq 3000 (PE150, ∼12 GB/sample).

Genomic DNA extraction for genotyping the qWmCSV1.1 region in the individuals of the different F_2_ and BC populations was performed on either seed or young leaf tissues, and followed a protocol described by Tzuri et al. (2026) with slight modifications: For DNA extraction from leaf tissue, a small piece of ∼1 cm^2^ was trimmed from young seedlings at the developmental stage of two real leaves. For seed tissue, each seed was chopped at its distal end by a nail clipper, and the resulting chip was separated to the inner cotyledons tissue and the testa (tough outer coat). The testa fragment was discarded and only the chip of the cotyledons was further used in the DNA extraction. Extracted genomic DNA was diluted in water 1:50, and 1-3µl of the diluted DNA solution was used for PCR with Taq PCR MasterMix (abm). The annealing temperature for all primers (listed in Table SX) was 58°C.

### Bulk segregant analysis by sequencing (QTL-Seq)

DNA samples from the selected resistant and susceptible tail segregants from CS × DW and CG × DW F_2_ populations were prepared in two bulks for each population. These samples were used for whole-genome resequencing (WGS) performed by Syntezza Bioscience to an average depth of ∼30×. All raw reads were mapped to the watermelon reference genome, Charleston Gray v2.5 (Wu et al. 2019) using the Burrows–Wheeler Aligner (BWA), producing analysis-ready BAM files for variant discovery with the Broad Institute’s Genome Analysis Toolkit (GATK) (McKenna et al. 2010). Polymorphic sites were extracted from the vcf file that was further filtered to a total depth of >20 reads per site. The read-depth information for the SNPs in the resistant and susceptible bulks was obtained to calculate the SNP-index (Takagi et al. 2013). For each site, we then calculated within each bulk the ratio of the number of ‘reference’ reads to the total number of reads, which represented the SNP-index of that site. The difference between the SNP-index of resistant and susceptible pools in each population was calculated as ΔSNP-index. The sliding window method was used to draw the ΔSNP-index trend line. Candidate genomic regions associated with TSS were defined surrounding a ΔSNP-index ≥0.4. We performed whole-genome scans to identify genomic regions with significant ΔSNP-index signals.

### ’Bulk-opening’ and validation of QTL-Seq signals using PCR markers

To validate the QTLs detected through bulk sequencing analysis and to obtain detailed descriptions of the effects and percent variation explained by each QTL, we developed specific PCR markers for QTL peaks (**Supplementary Table S1**) and genotyped all the lines that composed the bulks in the two populations. To identify relevant polymorphic sites at the QTL peaks within each of the parental pairs, we compared the parental lines sequences in the target region. For each QTL we searched for polymorphic InDels at the peak and at the two ends of the confidence interval. Raw genome sequences were then reviewed in these regions using the Integrative Genome Viewer (IGV) (Robinson et al. 2011) and only InDels that displayed clean presence/absence of sequence reads that matched the predicted InDel profile were analyzed further. Primers were designed flanking InDel intervals and were first tested on the parental accessions and F1s of the populations. PCR products were run on 2.5% agarose gel. Validated InDels, showing clear co-dominant polymorphisms, were used to genotype all the resistant and susceptible selected lines from the two populations.

## Results

### Characterization of WmCSV resistance in DW and its inheritance in F₁ and F₂ progeny

Following WmCSV inoculation, the two cultivated watermelon varieties, Crimson Sweet (CS) and Charleston Gray (CG), developed pronounced disease symptoms, including leaf chlorosis, mosaic, and deformation, whereas the *egusi watermelon (Citrullus mucosospermus)* accession DW remained symptomless (**Fig. 1A**). Consistent with these observations, the F₁ hybrids derived from crosses of DW with either CS or CG also displayed no visible symptoms, suggesting that resistance in DW is dominant. Disease symptoms were evaluated using a Disease Severity Index (DSI) ranging from 0 (no visible symptoms) to 3 (severe symptoms), as illustrated in **Fig. 1B**. The distribution of DSI values further confirmed the contrasting responses of the parental genotypes and their progeny (**Fig. 1C**). While the majority of CG and CS plants exhibited moderate to severe symptoms, all DW plants and nearly all F₁ plants were classified as symptomless or showed very low symptom severity. In contrast, both F₂ populations displayed segregation for disease response, with plants distributed across different DSI categories. Nevertheless, a substantial proportion of plants in each F₂ population remained symptomless, consistent with the contribution of dominant resistance alleles inherited from DW.

Viral DNA quantification provided further support for the contrasting resistance responses among the parental genotypes and F₁ hybrids (**Fig. 1D**). Viral accumulation increased progressively in the susceptible parental lines, CG and CS, reaching a peak at 21 days post-inoculation (dpi). In contrast, DW maintained very low viral DNA levels throughout the evaluation period. Similarly, both reciprocal F₁ hybrids (CS × DW and CG × DW) exhibited very low viral accumulation, comparable to that observed in DW, despite exposure to WmCSV. Together, the symptom severity and viral accumulation data demonstrate that DW carries a strong resistance trait that is expressed in F₁ progeny when crossed with susceptible cultivated watermelon varieties. The segregation of disease symptoms in the two corresponding F₂ populations further indicates that the resistance can be genetically dissected and provides the basis for subsequent mapping analyses.

### BSA-Seq identifies a major WmCSV resistance QTL on chromosome 1 in both segregating populations

To identify genomic regions associated with WmCSV resistance, bulked-segregant analysis coupled with sequencing (BSA-Seq) was performed independently in the CS × DW and CG × DW F₂ populations. Genome-wide analysis of the ΔSNP-index revealed a major resistance-associated signal on chromosome 1 in both populations (**Fig. 2A,C**). In the CS × DW population, the chromosome 1 signal exceeded the predefined significance threshold of 0.40 within a region highlighted in **Fig. 2A**. A similar significant signal was detected in the CG × DW population, with the corresponding peak also located on chromosome 1 (**Fig. 2C**). The detection of a major QTL in the same chromosome in both independently derived populations provides evidence for a common genetic region underlying the resistance contributed by DW.

**Figure 2:**
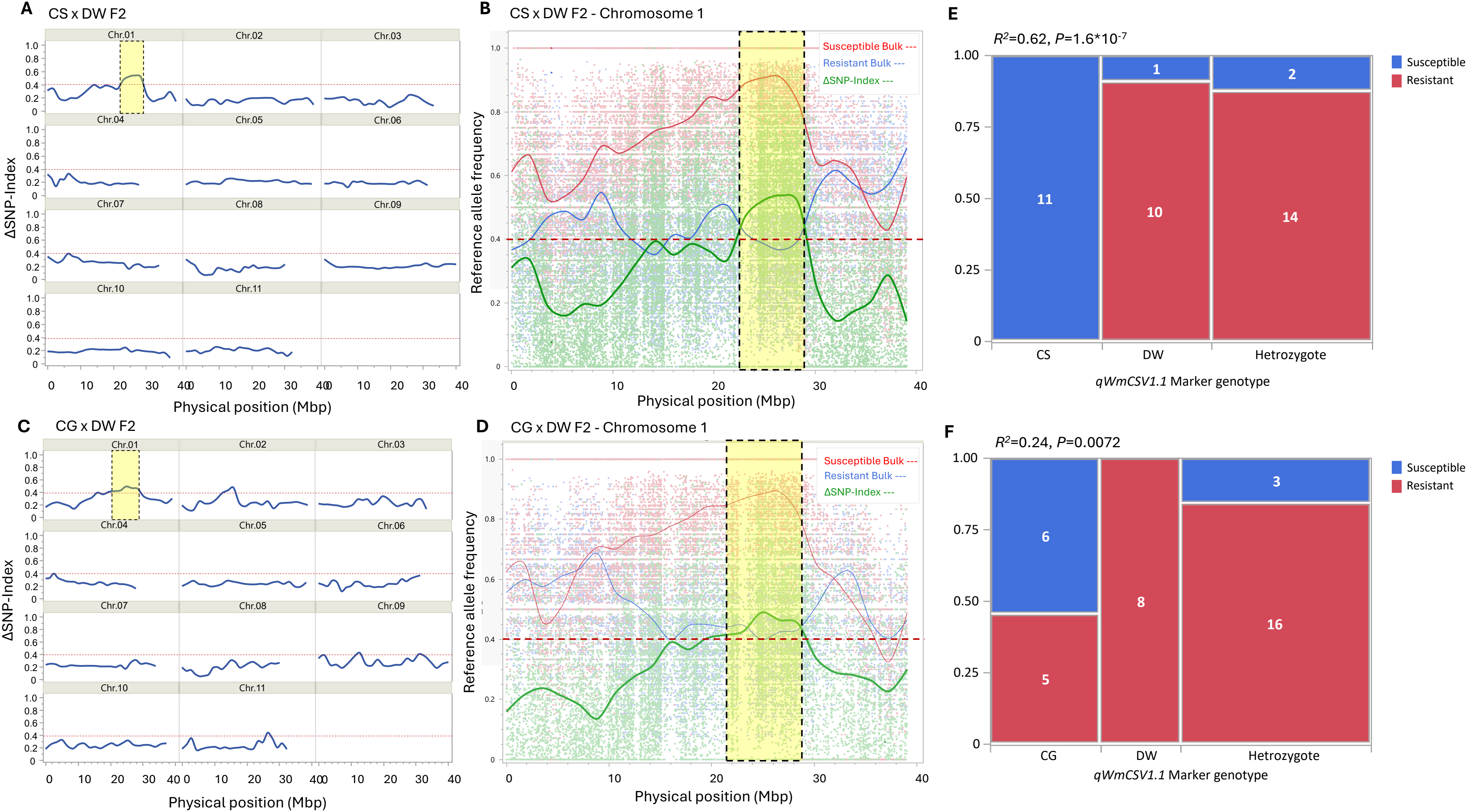
Mapping of WmCSV resistance QTLs through BSA-Seq in two segregating populations. A) Whole-genome QTL analysis at the CS x DW F_2_ population. Trend line represents running-average of ΔSNP-Index values. Each box represents a single chromosome. Horizontal dashed red lines indicate the significance threshold (>0.40). Yellow rectangle indicates the significant Chromosome 1 QTL interval. X-axis present the physical positions on the Watermelon reference genome (Charleston Gray v2.5). B) Zoom-in on chromosome 1 of the CS x DW F_2_ population. Trend lines of running averages of allele frequencies at the bulks and derived ΔSNP-Index are presented. Yellow rectangle indicates the significant Chromosome 1 QTL interval. Horizontal dashed red line indicates the significance threshold (>0.40). Background points are allele frequencies at all the SNPs used for the analysis. C) Whole genome ΔSNP-Index analysis of CG x DW F_2_ population. Trend line represents running-average of ΔSNP-Index values. Each box represents a single chromosome. Horizontal dashed red lines indicate the significance threshold (>0.40). Yellow rectangle indicates the significant Chromosome 1 QTL interval. X-axis present the physical positions on the Watermelon reference genome (Charleston Gray v2.5). D) Zoom-in on chromosome 1 of the CG x DW F_2_ population. Trend lines of running averages of allele frequencies at the bulks and derived ΔSNP-Index are presented. Yellow rectangle indicates the significant Chromosome 1 QTL interval. Horizontal dashed red line indicates the significance threshold (>0.40). Background points are allele frequencies at all the SNPs used for the analysis. E) Contingency analysis for phenotypic response to WmCSV by qWmCSV1.1 QTL genotype at the CS X DW F2 tail-segregants. Numbers within each rectangle represents the number of F_2_ plants. R^2^ and significance of the marker-trait association are provided above the graph. F) Contingency analysis for phenotypic response to WmCSV by qWmCSV1.1 QTL genotype at the CG X DW F_2_ tail-segregants. Numbers within each rectangle represents the number of F_2_ plants. R^2^ and significance of the marker-trait association are provided above the graph.

A closer examination of chromosome 1 revealed a distinct divergence in allele frequencies between the resistant and susceptible bulks across the identified QTL intervals in both populations (**Fig. 2B,D**). The contrasting allele-frequency patterns and corresponding ΔSNP-index signals were consistent with enrichment of the DW-derived resistance-associated allele in the resistant bulks. Together, these results identified a common major resistance-associated QTL on chromosome 1, designated qWmCSV1.1. To further assess the association between qWmCSV1.1 and resistance, marker genotypes within the QTL region were examined in the phenotypically selected tail-segregant plants from both F₂ populations (**Fig. 2E,F**). In the CS × DW population, the marker genotype was strongly associated with the resistance phenotype (*R²* = 0.62, *P* = 1.6 × 10⁻⁷). Plants homozygous for the CS allele were predominantly susceptible, whereas plants homozygous for the DW allele and heterozygous plants were predominantly resistant (**Fig. 2E**). A significant association was also detected in the CG × DW population (R² = 0.24, P = 0.0072; **Fig. 2F**). In this population, all plants homozygous for the DW allele were classified as resistant, while the CG-homozygous group showed a more mixed response. Most heterozygous plants were also resistant. Thus, marker-trait association analysis in both populations further supported the contribution of the chromosome 1 region to WmCSV resistance, with a particularly strong association observed in the CS × DW population.

Collectively, the BSA-Seq and tail-segregant analyses identify qWmCSV1.1 as a major genomic region associated with the dominant WmCSV resistance inherited from DW. The consistent detection of this region in two independent genetic backgrounds provided the basis for its subsequent validation in an advanced backcross population.

### Validation of the chromosome 1 resistance QTL in segregating and advanced backcross populations

To further validate the association between qWmCSV1.1 and WmCSV resistance, the relationship between marker genotype at the QTL region and disease response was evaluated in independent experiments using the CS × DW F₂ population and an advanced backcross population derived from the same cross (**Fig. 3**). In the August 2023 seedling experiment, a highly significant association was detected between qWmCSV1.1 marker genotype and disease response in an F₂ population (*R²* = 0.58, *P* = 1.2 × 10⁻¹³; **Fig. 3A**). All 15 plants homozygous for the DW allele were classified as resistant, whereas 35 of the 39 plants homozygous for the CS allele were susceptible. Heterozygous plants were predominantly resistant, with 17 resistant and 3 susceptible individuals. A significant association between marker genotype and disease response was also observed in the advanced backcross population (BC_2_F_2_) evaluated in April 2024 (*R²* = 0.54, *P* = 4.5 × 10⁻⁷; **Fig. 3B**). In this population, all 16 plants homozygous for the DW allele were symptomless, whereas plants homozygous for the CS allele displayed a range of disease severity levels, with most exhibiting moderate to severe symptoms.

**Figure 3:**
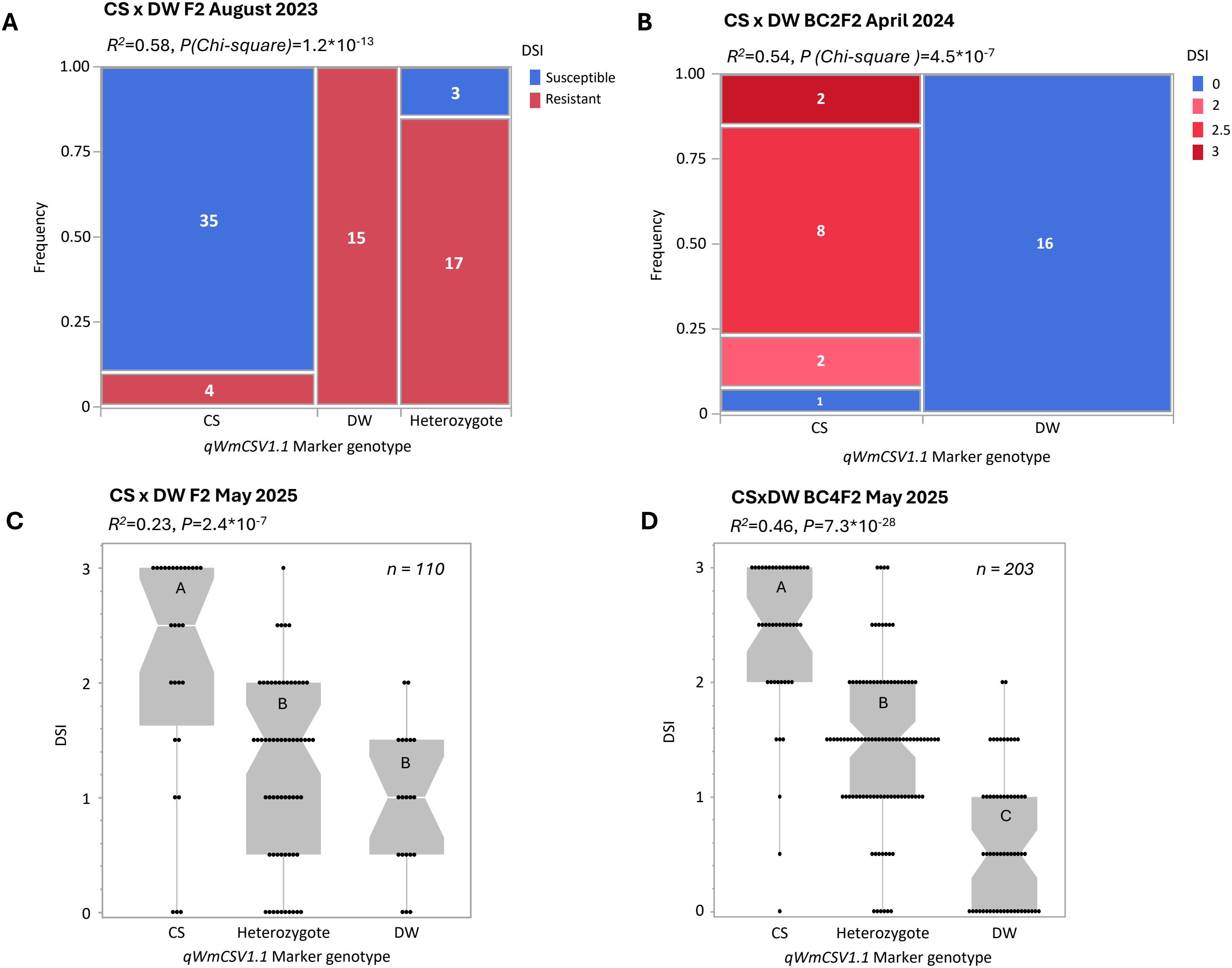
Validation of qWmCSV1.1 QTL in F2 and advanced backcross populations. **A-B)** Contingency analysis for phenotypic response to WmCSV by qWmCSV1.1 QTL genotype at the CS X DW F_2_ in a seedling experiment in August 2023 **(A)** and in a seedling experiment at the CS X DW BC_2_F_2_ in April 2024 **(B)**. Numbers within each rectangle represents the number of plants in each category. R^2^ and significance of the marker-trait association in a chi-square statistical test are provided above the graph. DSI: Disease symptoms index. **C-D)** Analysis of variance and mean comparison for phenotypic response to WmCSV by qWmCSV1.1 QTL genotype at the CS X DW F_2_ in a seedling experiment in May 2025 **(C)** and in a seedling experiment at the CS X DW BC_4_F_2_ at the same season **(D)**. R^2^ and significance of the marker-trait association in a statistical test are provided above the graph. Genotypes that don’t share common letter are significantly different at *P*<0.05.

The association between qWmCSV1.1 genotype and disease severity was further examined in larger seedling experiments conducted in May 2025. In a CS × DW F₂ population (n = 110), disease severity differed significantly among marker genotype classes (*R²* = 0.23, *P* = 2.4 × 10⁻⁷; **Fig. 3C**). Plants homozygous for the CS allele exhibited the highest DSI values and were significantly more susceptible than both heterozygous plants and plants homozygous for the DW allele. The latter two genotype classes did not differ significantly from each other. A similar, and more pronounced, association was detected in the advanced backcross population (n = 203; R² = 0.46, P = 7.3 × 10⁻²⁸; **Fig. 3D**). In this population, disease severity differed significantly among all three marker genotype classes, with the highest DSI values observed in plants homozygous for the CS allele, intermediate values in heterozygous plants, and the lowest values in plants homozygous for the DW allele.

Collectively, these results provide consistent evidence for the contribution of qWmCSV1.1 to WmCSV resistance across independent experiments and genetic populations. The significant association observed in the advanced backcross population, together with the clear differences in disease severity among marker genotype classes, supports the successful transfer and validation of the DW-derived resistance-associated region in a cultivated watermelon genetic background. These findings further establish qWmCSV1.1 as a promising target for marker-assisted introgression of WmCSV resistance into cultivated watermelon.

### Marker-assisted introgression of qWmCSV1.1 into four cultivated watermelon backgrounds

Following the identification and validation of qWmCSV1.1, a marker-assisted backcrossing strategy was implemented to introgress the DW-derived resistance-associated region into four cultivated watermelon varieties: Crimson Sweet (CS), Charleston Gray (CG), Red & Sweet (R&S), and Dixilee (DL). The breeding scheme involved crossing each recurrent parent with the resistant donor DW, followed by successive backcross generations and marker-assisted selection for the DW allele at qWmCSV1.1 (**Fig. 4A**). Using this approach, advanced backcross lines carrying the target region were developed in all four genetic backgrounds. The resulting lines included CS × DW BC₅, CG × DW BC₄, R&S × DW BC₂, and DL × DW BC₂.

**Figure 4:**
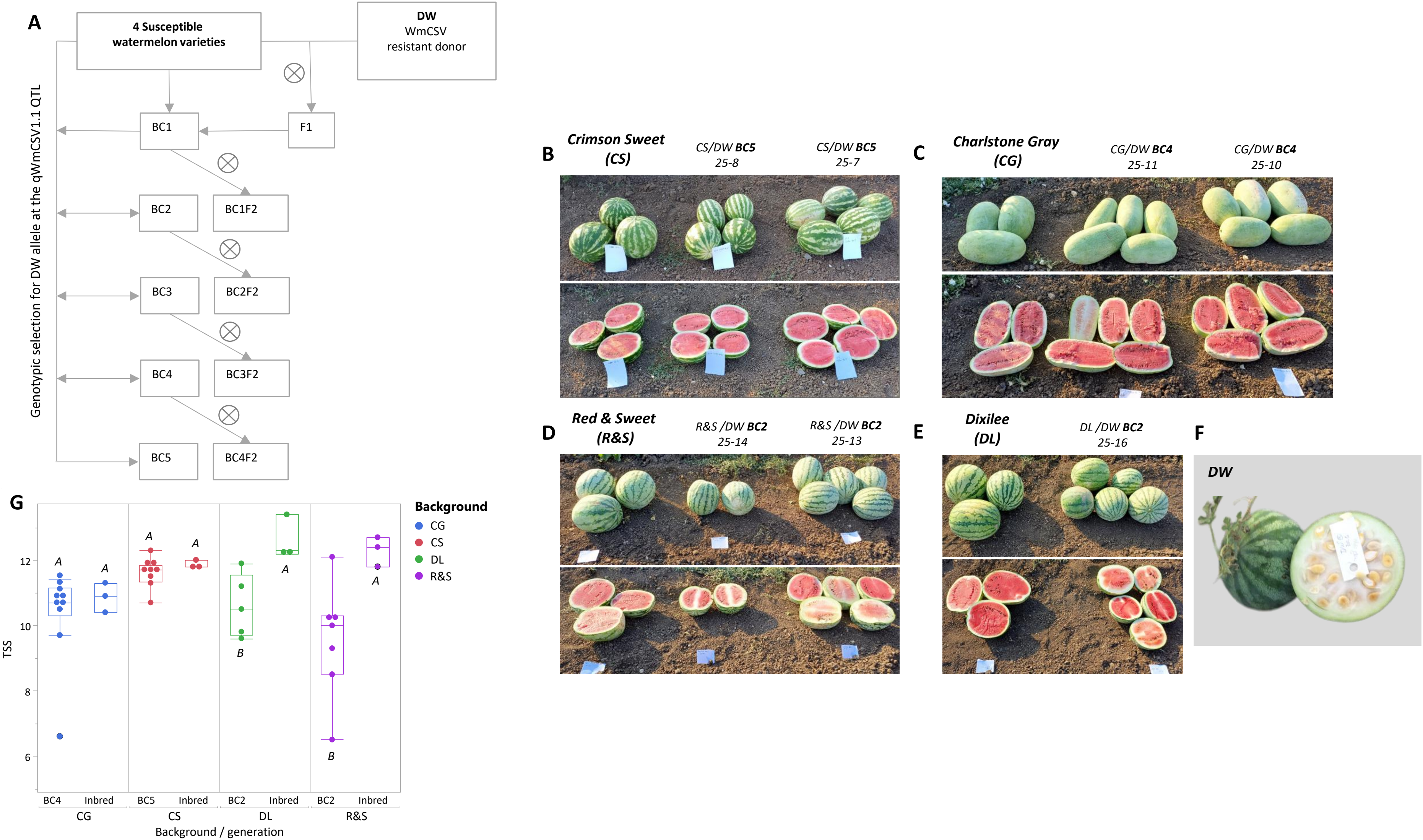
Marker-assisted introgression of the qWmCSV1.1 QTL into 4 watermelon varieties. **A)** Schematic illustration of the Marker-assisted backcross (BC) program for introgression of the chromosome 1 QTL from DW into susceptible varieties. Details on genotypic selection are provided in the materials and methods. **B-E)** Representative fruits of BC lines compared to recurrent parents at the CS background (**B**), CG background (**C**), R&S background (**D**) and DL background (**E**). **F)** fruit of the WmCSV resistant donor parent, DW. **G)** Analysis of total soluble solids (TSS) in fruit flesh of BC lines compared to recurrent parents in 4 genetic backgrounds. Mean comparisons are performed within each background. Genotypes that don’t share common letter are significantly different at *P*<0.05.

Representative fruits from the backcross-derived lines and their corresponding recurrent parents are shown in **Fig. 4B–E**. The fruit images demonstrate the recovery of the characteristic fruit appearance of each cultivated background following introgression of the DW-derived region. The CS × DW BC₅ and CG × DW BC₄ lines retained fruit characteristics resembling those of their respective recurrent parents (**Fig. 4B,C**). Similarly, the R&S × DW BC₂ and DL × DW BC₂ lines produced fruits with the general appearance of their corresponding parental varieties, with clear evidence of lower recovery of recurrent parent characteristics due to the less advanced backcross generation (**Fig. 4D,E**).

To evaluate whether introgression of the target region affected fruit quality, total soluble solids (TSS) were measured in fruit flesh and compared between the backcross-derived lines and their respective recurrent parents (**Fig. 4F**). No significant differences in TSS were detected between the backcross-derived lines and recurrent parents in the CS and CG backgrounds. In contrast, significantly lower TSS values were observed in the DL × DW BC₂ and R&S × DW BC₂ lines compared with their respective recurrent parents, in line with the earlier backcross generation in these lines.

## Discussion

The increasing incidence and geographical expansion of watermelon chlorotic stunt virus (WmCSV) pose a significant challenge to watermelon production, particularly in regions characterized by high whitefly populations and favorable conditions for virus spread. Although vector management remains an important component of disease control, host genetic resistance represents a more sustainable approach for reducing disease losses and limiting dependence on insecticide applications. In this study, we identified *egusi watermelon (Citrullus mucosospermus)* accession DW as a promising source of strong resistance to WmCSV and characterized its inheritance and genetic architecture. Through the analysis of two independent segregating populations, we identified a major resistance-associated QTL on chromosome 1, qWmCSV1.1, and subsequently validated its contribution to resistance in an advanced backcross population. Furthermore, marker-assisted introgression of this region into several cultivated watermelon backgrounds demonstrates its potential application in resistance breeding.

The resistance response observed in DW was particularly pronounced. Following WmCSV inoculation, DW plants remained symptomless and accumulated very low levels of viral DNA, in contrast to the severe symptoms and high viral accumulation observed in the susceptible cultivated varieties CS and CG. Importantly, the resistant phenotype was also expressed in all F₁ progeny derived from crosses with either susceptible parent, supporting dominant inheritance (**Fig. 1**). The combination of symptom suppression and reduced viral accumulation suggests that DW exhibits resistance that restricts virus infection or multiplication, rather than merely tolerating infection without developing symptoms. This distinction is important because reduced virus accumulation may also limit the potential for infected plants to serve as virus sources for whitefly-mediated transmission, as has been shown for whitefly-acquisition and transmission of tomato yellow leaf curl virus (TYLCV, another begomovirus) from TYLCV-resistant tomato plants (Lapidot et al. 2001). Nevertheless, direct assessment of virus acquisition and transmission would be required to establish whether DW reduces its epidemiological contribution as a virus reservoir.

The segregation patterns observed in the two F₂ populations, together with the BSA-Seq results, suggest that resistance in DW has a complex genetic basis involving a major locus and potentially additional genetic factors. The identification of qWmCSV1.1 on chromosome 1 in both the CS × DW and CG × DW populations provides strong evidence that this region represents a major component of the resistance response (**Fig. 2**). Its detection in two populations derived from different susceptible cultivated backgrounds increases confidence that the association is not specific to a single cross. The additional genomic signals detected in the BSA-Seq analyses may indicate the presence of minor-effect loci contributing to resistance. Such a genetic architecture is consistent with the segregation of a range of disease responses in the F₂ populations, despite the strong resistance phenotype observed in the parental accession and F₁ hybrids. The relative contributions and interactions of these loci, however, remain to be determined through further mapping and validation.

An important finding of this study is the validation of qWmCSV1.1 beyond its initial identification by BSA-Seq. Marker-trait association analyses in the F₂ populations demonstrated a significant relationship between the chromosome 1 genotype and disease response, with the strongest association observed in the CS × DW population. More importantly, this relationship was reproduced in additional populations, including an advanced backcross population in which the DW-derived region was introgressed into the cultivated CS background. Plants carrying the DW allele at qWmCSV1.1 exhibited significantly lower disease severity than plants carrying the CS allele. The association observed across independent experiments and genetic generations supports a genuine contribution of this genomic region to resistance. The differences among genotype classes also suggest that the locus may exhibit a dosage-dependent effect, although additional experiments will be needed to distinguish its effect from interactions with other segregating loci and genetic background effects. Collectively, these results provide a strong basis for considering qWmCSV1.1 a major target for marker-assisted selection.

The successful transfer of the qWmCSV1.1 region into four cultivated watermelon backgrounds further demonstrates the breeding potential of the DW resistance source. Marker-assisted selection enabled retention of the target region during backcrossing while progressively recovering the genetic background of the recurrent parents. Evaluation of representative fruits indicated that the advanced CS- and CG-derived lines retained fruit characteristics resembling their respective cultivated parents. Consistent with this observation, no significant differences in total soluble solids were detected between the backcross-derived lines and recurrent parents in these two backgrounds. In contrast, reduced TSS was observed in the earlier-generation R&S and DL backcross lines. These differences may reflect the greater proportion of residual donor genome expected in earlier backcross generations. Importantly, these results illustrate the value of combining molecular selection with evaluation of horticultural traits when transferring resistance from wild relatives into elite cultivars.

The identification of DW also expands the available genetic resources for WmCSV resistance in watermelon. Previous work has identified sources of resistance to WmCSV in melon (Yousif et al. 2007), and *C. amarus* has been recognized as a valuable source of resistance to several other important watermelon pathogens, including Fusarium wilt and Papaya ringspot virus (Branham et al. 2020; Ganaparthi et al. 2024). The present findings add WmCSV resistance to the range of potentially useful traits available from this wild watermelon relative. The chromosome 1 region identified here provides an initial genomic framework for further investigation of the underlying resistance mechanism. Fine-mapping, candidate-gene analysis, and functional characterization will be important next steps toward identifying the genetic determinants of resistance and developing diagnostic markers suitable for routine breeding applications.

In conclusion, this study identifies *egusi* watermelon *(Citrullus mucosospermus)* accession DW as a promising source of dominant WmCSV resistance, establishes qWmCSV1.1 as a major resistance-associated locus, and demonstrates its contribution to resistance following introgression into a cultivated watermelon background. The development of marker-assisted backcross lines in multiple cultivated varieties provides an important step toward the practical utilization of this resistance source. Further characterization of the major and minor resistance loci, together with evaluation of resistance stability under field conditions and across different WmCSV isolates, will be essential for translating these findings into durable, commercially useful resistance. Ultimately, the incorporation of DW-derived resistance into cultivated watermelon could contribute to more sustainable WmCSV management and improved production stability in affected growing regions.

## Supplementary data

**Supplementary Table S1:** Primers and PCR products for InDel markers at the qWmCSV1.1 interval.

## Acknowledgements

The authors are very grateful to Mr. Eliezer Zuckerbaun for providing seeds of the watermelon genotype DW. We thank Ben Itzhaki, Zohar Ben-Simhon and the farm team at Newe Ya‘ar for technical assistance in setting the field and greenhouse trials and for plant maintenance. We would also like to thank Ayala Meir for assistance in seed production for this project.

## Author contributions

AG and ML: conceptualization; TI, TSR, DG, ML and AG: investigation; TI, TSR, DG and AG: formal analysis; AG: visualization; AG and ML: writing - original draft; All authors: writing - review & editing of final version; AG and ML: funding acquisition.

## Data availability statement

The data supporting the findings of this study are available within the paper and within its supplementary materials published online.

